# A single-cell lung atlas identifies a lymphoid-enriched endotype associated with exacerbations in chronic obstructive pulmonary disease

**DOI:** 10.64898/2026.12.22.776263

**Authors:** Zhuo Ma, Qifeng Yang, Jianhong Liu, Enze Deng, Siyun Zhong, Jinghao Liang, Jingna Zhang, Xiaopeng Xu, Wenxin Xu, Jiachen Jia, Qingmei Shen, Guangze Xia, Yang Peng, Nanshan Zhong, Fulong Yu, Zhihua Guo, Xiaoying Fan

**Author notes:** These authors jointly supervised this work: Xiaoying Fan, Zhihua Guo, Fulong Yu, Nanshan Zhong. These authors contributed equally (Zhuo Ma, Qifeng Yang, Jianhong Liu).

## Abstract

Chronic obstructive pulmonary disease (COPD) is clinically heterogeneous, but lung cellular features associated with subsequent exacerbations remain incompletely defined. We constructed a single-cell transcriptomic atlas of lung parenchyma from 101 individuals, spanning healthy controls and patients across COPD severity stages. Integration with clinical phenotypes and one-year exacerbation follow-up linked structural and immune cell composition to clinical heterogeneity. Transcriptional alterations were already evident in mild COPD, involving goblet cells and multiple fibroblast and macrophage populations. Regulatory inference suggested increased ATF3 and AP-1 activity in mesenchymal cells in mild COPD, whereas NFKB1 was broadly upregulated across structural and immune compartments in severe COPD. Clustering by immune cell composition identified myeloid-enriched and lymphoid-enriched COPD groups. The lymphoid-enriched group experienced more exacerbation events during follow-up. A transcriptional signature derived from this group was elevated in patients with subsequent exacerbations in an independent sputum cohort. The lymphoid-enriched group also exhibited distinct inferred goblet cell–lymphocyte interactions involving MHC-I signaling. We further developed scPIT, a deep learning model integrating single-cell transcriptomes and clinical features to predict lung function. Exploratory attribution analyses identified cell-type-specific and gene-level contributions to model predictions. Together, these findings link lung cellular remodeling to COPD clinical heterogeneity and nominate a lymphoid-enriched immune endotype associated with exacerbation burden for further evaluation in patient stratification.

## Background

Chronic obstructive pulmonary disease (COPD) is a leading cause of global mortality, yet the cell-specific transcriptional dynamics associated with disease severity and clinical heterogeneity remain poorly understood^1–7^. Acute exacerbations of COPD (AECOPD) accelerate clinical deterioration, increase health-care use, and identify patients at high future risk^8–10^. Current risk stratification relies largely on clinical history, symptoms, and spirometry, which do not fully capture the tissue cellular programs that may underlie exacerbations-prone disease^11–13^.

Single-cell RNA sequencing (scRNA-seq) has transformed the study of human lung disease by resolving cell states that are obscured in bulk tissue analyses. In COPD, prior single-cell studies have described epithelial remodeling, altered macrophage and lymphocyte states, and disruption of the alveolar niche^14–21^. However, most studies have emphasized cross-sectional disease status or airflow limitation rather than clinically actionable endotypes linked to exacerbations risk. A framework for COPD endotyping at the cellular level of lung tissue could complement established clinical phenotypes and provide a mechanistic foundation for biomarker development.

We therefore constructed a large-scale scRNA-seq atlas on fresh human lung parenchyma from healthy non-smokers, healthy smokers, and patients in different Global Initiative for Chronic Obstructive Lung Disease (GOLD) stages. We integrated cellular composition, transcriptional programs, clinical metadata, and one-year AECOPD follow-up. Based on the comprehensive atlas, we reported a lymphoid-enriched COPD endotype linked to AECOPD and identify goblet cell-immune crosstalk as a candidate tissue feature of exacerbations risk disease. Finally, we developed scPIT, a deep learning model integrating single-cell transcriptomes and clinical features to predict lung function and identified cell-type-specific and gene-level contributions to model predictions. Our findings provide a translational roadmap for patient stratification and targeted intervention in COPD.

## Methods

### Human sample collection

This study was approved by the Ethics Committee of The First Affiliated Hospital of Guangzhou Medical University (Approval No. 2018-92), and all procedures involving human tissues were conducted in accordance with the approved ethical guidelines. The diagnosis of chronic obstructive pulmonary disease (COPD) was established based on the Global Initiative for Chronic Obstructive Lung Disease (GOLD 2023) criteria^22^. Human lung parenchyma samples were obtained from patients who underwent surgical procedures at the same medical center. To ensure sample homogeneity and minimize confounding factors, strict exclusion criteria were applied. Patients were excluded based on comprehensive evaluations of chest CT scans, medical history, hospital records, and pathological findings if they had comorbidities such as pulmonary fibrosis, asthma, tuberculosis, lung cancer, autoimmune diseases, or if they were pregnant, or had significant occupational exposure to airborne pollutants (e.g., coal miners). During sample collection, lung tissues were obtained by surgeons during lung nodule resection surgery and subsequently processed by pathologists. Specimens were selected from regions 2–3 cm away from the nodule margin. Histopathological examination confirmed that most nodules were inflammatory, with some identified as precancerous lesions. This study was conducted in compliance with the ethical principles of the Declaration of Helsinki and its subsequent amendments. Written informed consent was obtained from all participants prior to enrollment.

Clinical data, including chest CT images, mMRC scores (GOLD 2023), CAT scores (GOLD 2023), and lung function tests, were collected within one month before surgery during a stable non-exacerbation period.

### Acute exacerbation of COPD (AECOPD) assessment

The frequency of acute exacerbations was assessed during follow-up approximately one year after surgery. Acute exacerbation was defined according to the clinical guidelines that COPD patients typically present with complaints of dyspnea (difficult or labored breathing), activity limitation, and/or cough with or without sputum production, and may experience acute respiratory episodes characterized by worsening of respiratory symptoms. Events were classified according to treatment intensity as mild, moderate, or severe: mild events required increased use of bronchodilators alone, moderate events required antibiotics and/or systemic corticosteroids, and severe events required emergency department visit or hospitalization. The number of AECOPD events during follow-up was used as an event-count outcome. To quantify exacerbation burden, we also defined a study-specific AECOPD burden score based on event severity, assigning 1 point for mild, 2 points for moderate, and 3 points for severe events. Patients were further classified as having any AECOPD or no AECOPD during follow-up. Frequent AECOPD was defined as two or more moderate exacerbation events or one or more severe exacerbation events during follow-up.

### CT quantification of emphysema and airway remodeling

Volumetric non-contrast axial inspiratory CT scans were acquired using a standardized protocol with breath-holding training supervised by a radiotechnologist^23^. Images were reconstructed using vendor-specific parameters: 0.625 mm slice thickness with B35f kernel (GE Revolution CT), 0.75 mm with B31f (Siemens Somatom Force), and 0.9 mm with FC03 (Toshiba Aquilion), to achieve near-isotropic voxels (x/y/z-axis variation <5%). Quantitative analysis of emphysema extent was performed using a dedicated software program (AVIEW 1.1.42.2001-win, Coreline Soft Co. Ltd.)^24^. Emphysema was quantified using the 15th percentile lung density method (Perc 15) on inspiratory CT, and the percentage of low attenuation areas (LAA%) was calculated by the percentage of lung voxels below the −950 HU attenuation threshold (LAA-950) ^25^. To facilitate comparisons between individuals, a useful measure known as AWT-Pi10 was derived from the regression equation:

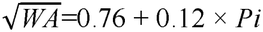

where *Pi* represents internal perimeter, *WA* represents Wall Area. AWT-Pi10 represents the square root of the wall area for a hypothetical airway with an internal perimeter of 10 mm^26,27^.

### Sample processing for scRNA-seq library construction and sequencing

For scRNA-seq library construction, the samples were washed with PBS (Gibco), cut into millimeter pieces and digested in DMEM (Gibco) with 500U/ml Collagenase Type I (Gibco, 17100–017), 2U/ml Papain (Worthington Biochemical, LS003126) and 0.33U/ml DNase I (Worthington Biochemical, LS002139) at 37 °C for 45 min. After digestion, cell suspensions were filtered through 40-μm cell strainers (Falcon) and centrifuged at 300g for 10 minutes at 4°C. After removing the supernatant, cell suspensions were washed with PBS and centrifuged again. After discarding the supernatant, cell suspensions were resuspended in red blood cell lysis buffer (Roche) at room temperature for 1 min. After centrifugation, carefully discard the supernatant, then wash the cells twice with PBS buffer added with 10% FBS (Gibco). Then single-cell suspensions were stained with fluorescent-conjugated antibodies against CD45 (1:200, BioLegend, cat#368512), for 30 minutes at 4°C. Cells were sorted on a Sony (70 μm nozzle) using a gating strategy that defined immune cells as CD45⁺ and non-immune cells as CD45⁻. Sorted populations were pooled to recapitulate tissue cellular heterogeneity. Cell counting was performed by an automated cell counter (DeNovix), and samples with a minimal cell viability of 90% were used for scRNA-seq with a target recovery of 10000 cells.

Cells were loaded on Chromium Controller (10x Genomics) to generate single-cell gel beads in the emulsion according to the manufacturer’s instructions. scRNA-seq library construction was performed using Chromium Next GEM Single Cell 3′ Kit v3.1 (10x Genomics). The transcriptome libraries were subjected to high-throughput sequencing with the PE150 mode.

### scRNA-seq data processing

The sequencing output files were processed with Cell Ranger (v8.0.0) with default parameters, aligning reads to the GRCh38 (hg38) reference genome. SoupX (v1.6.2)^28^ was deployed to remove ambient RNA contamination from each count matrix, and the data were then inputted to the Scanpy (v1.10.3)^29^ workspace. Cells with UMI counts between 1000-50000, gene numbers between 500-8000, mitochondrial gene count percentages lower than 15% and hemoglobin count percentages lower than 5% were used for further analysis. Totally 825,158 cells were used for downstream analysis.

Genes were normalized by the total counts per cell with default parameters. The top 2000 highly variable genes were selected for downstream analysis. The effects of the total counts and the percentage of mitochondrial gene counts per cell were regressed out and then scaled by z-score. Principal component analysis (PCA) was performed with a scaled matrix, followed by BBKNN tool^30^ which integrated in Scanpy workflow with the top 50 principal components (PCs) to remove the batch effects. Next, Uniform Manifold Approximation and Projection (UMAP) dimension reduction was performed with default parameters to visualize the data in a two-dimensional space.

### Cell clustering and annotation

To ensure the accuracy of cell annotation, we performed two rounds of cell clustering and annotation. We performed the first round of Leiden clustering (resolution = 0.3) on the nearest neighbor graphs constructed from top 60 PCs in Scanpy workspace and we identified 21 cell clusters. Then we manually annotated six major cell types including epithelial (*EPCAM*, *CDH1*), mesenchymal (*COL1A2*, *DCN*), mesothelial (*UPK3B*, *WT1*), endothelial (*CDH5*, *CLDN5*), myeloid (*PTPRC*, *ITGAM*, *FCGR3B*) and lymphoid (*PTPRC*, *CD3E*, *CD79B*) cells. In addition to the mesothelial cells, we reclassified and annotated the other five major types of cells. Epithelial, mesenchymal, endothelial, myeloid and lymphoid cells were extracted respectively, followed by repeating the analysis including top 2000 highly variable genes selected (top 3000 highly variable genes for epithelial cells), the effects of the total counts and the percentage of mitochondrial gene counts per cell were regressed out and scaled, PCA matrix performed, batch effect removed by BBKNN tool and UMAP dimension reduction performed. The second round of Leiden clustering was based on nearest neighborhood graphs constructed from top 50 PCs in each major cell types respectively. To accurately identify rare cell types (such as PNEC in epithelial cells, VSM in mesenchymal cells), and an appropriate resolution was determined for leiden clustering (1.0 for epithelial cells, 1.5 for mesenchymal cells, 0.6 for endothelial cells, 1.0 for myeloid cells and 1.2 for lymphoid cells). We then performed manual annotation of the Leiden clusters by integrating the automated annotation results from Human Lung Atlas by CellTypist (v1.7.1) and marker genes from existing lung single-cell transcriptomic datasets. The markers for cell annotation used in the second round is listed in Figure S4B, S5B, S6B and S7B. Meanwhile, 77,073 cells expressing two sets of well-studied canonical markers of major cell types were labeled as doublets and excluded from the following analysis. Marker genes for each cell type were calculated by Wilcoxon rank-sum test in Scanpy. P value was adjusted by Benjamini-Hochberg method. Only genes for adjusted p value < 0.05 and |log2 fold change| > 0.5 were selected. Comparison of cell annotations between different datasets was performed by CellHint (v1.0.0) workflow^31^. We combined these datasets in Scanpy and used top 8000 highly expressed genes for scaling and top 50 PCs for harmonization with default parameters by harmonize function. The comparison results were displayed by treeplot function.

### Pseudotime and trajectory analysis

Pseudotime analysis was completed with the Monocle3 package (v1.3.7)^32^. The gene expression matrix and UMAP layout were imported to the CellDataSet object. The *learn_graph* functions were used to build trajectories with the default parameters. The *order_cells* function was employed to measure the pseudotime of each cell, and cells were manually selected as root nodes of the trajectory graph. For gene expression dynamics visualization, we extracted a DEG-related expression matrix for cell types of interest and arranged the cells by pseudotime. Then, *smooth.spline* was applied to fit the gene expression.

### RNA velocity analysis

Loom files containing unspliced and spliced reads were generated from the python package velocyto (v0.17) for downstream analysis with default parameters^33^. Then, the python package scVelo (v0.3.2)^34^ was applied to estimate RNA velocity with a dynamic model by default parameters. Later, RNA velocities were projected into UMAP embedding and visualized by cell types.

### Gene Ontology (GO) analysis

GO analysis was performed with the package clusterProfiler (v4.10.1)^35^. P values were adjusted following Benjamini & Hochberg method. Only biological process GO terms with adjusted p value < 0.05 were selected.

### Differential gene expression analysis

Differential expressed genes (DEGs) were identified by Wilcoxon rank-sum tests in Seurat package (v4.3.0) for each cell type in different groups or conditions. P values were adjusted for multiple comparisons using the Benjamini-Hochberg procedure. Only genes for adjusted p value < 0.05 and |log2 fold change| > 0.25 were selected.

### Cell-cell interaction analysis

Cell-cell interaction analysis was performed with the package CellChat (v2.1.2)^36^. The CellChatDB.human database used in our analysis contains secreted signaling, ECM-receptor and cell cell contact ligand receptor (LR) interactions. The Seurat object was imported into CellChat object and processed according to the guidelines. The chord diagram of the signaling pathway and LR interactions of interest was fulfilled by the *netVisual_chord_gene* function. Only LR interactions with a p value < 0.05 were selected.

### Patient classification by non-negative matrix factorization (NMF)

To uncover latent cellular and patient-level patterns in the dataset, we classified patients into two groups based on the percentage of each immune cell type using NMF package. The matrix of percentage of each immune cell type in each patient was used as the input for NMF analysis. We applied NMF decomposition with rank = 2 and seed = 32 using the NMF function, iterated for 20 times to ensure stability. Two matrices, including basis matrix (cell-type weights, representing the contribution of each cell type to the latent factors) and coefficient matrix (patient weights, reflecting the association of each patient with the latent factors) were extracted. Basis matrix was scaled each row (cell type) to sum to 1, and coefficient matrix was scaled each column (patient) to sum to 1. Finally, hierarchical cluster maps were used to visualize the relationship between cell types and patients.

### Lung function prediction model by scPIT

A phenotypic inference model for predicting disease status at single-cell resolution (scPIT) was constructed using HVG expressions in each cell type and individual metadata (age, sex, and BMI), based on a Transformer encoder and perceptron architecture. For the single-cell data preprocessing, the top 500 high-variance genes of each cell type were screened by scanpy (v1.10.3), and 4118 HVGs were obtained by union. Next, individual cells were randomly selected while ensuring that the proportion of all individual cells remained similar to stabilize training and ensure consistent cell type distribution throughout model training and evaluation. For a total of 101 individuals, the HVG single cell matrix and metadata pairing information were divided into training set (80%) and validation set (20%). For the model training strategy, two-branch model input and multi-task training are used to merge individual single cell features with metadata features and finally predict individual FEV1%pred (regression task) and disease status (classification task). The Mean Squared Error (MSE) loss function **ℒ_MSE_** was used to compare predicted and observed FEV1%pred:

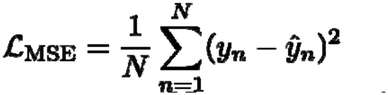

where the batch size is parameterized by ***N***, and ***y***_n_ and ***ŷ***_n_ are the observed and predicted values. The Binary Cross-Entropy (BCE) loss function **ℒ_BCE_** was used for classification between healthy (0) and diseased (1) labels:

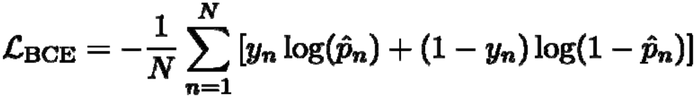

where the batch size is parameterized by ***N***, ***y_n_*** and is the ground truth label mapped to 0 or 1, ***p̂_n_*** is the sigmoid output representing the predicted probability for sample. During training, **ℒ_MSE_** and **ℒ_BCE_** are combined with a weighted sum, and backpropagation is performed based on the combined loss. The model is implemented using PyTorch (v2.5.1). Subsequently, the DeepLift method from the Captum (v0.7.0) was applied for interpretability analysis on the validation set.

We extracted samples which included lung function data from two external datasets (GSE173896 and GSE136831). The expression matrix was processed in Scanpy (v1.10.3) and the quality control filtration conditions of the cells are consistent with our dataset. The built-in ingest method in Scanpy was employed to re-annotate external datasets using our dataset as the reference atlas. And then these two datasets were merged and input into the scPIT standard process for lung function prediction. Further technical details of the scPIT model, including model parameters, implementation code, and weight matrices, are available at: https://github.com/Yu-Lab-Genomics/scPIT.

### Airway organoid derivation from human lung tissues

Primary airway epithelial cells were isolated from surgically resected lung tissues of COPD patients (n = 20) under approval by The First Affiliated Hospital of Guangzhou Medical University Ethics Committee (#2018-92). Tissues were dissected into 1–2 mm³ fragments, digested with 2 mg/mL collagenase I (Worthington), 2 U/mL DNase I (TaKaRa) in DMEM/F12 medium (Gibco) at 37°C for 45 minutes with gentle agitation. The cell suspension was filtered through 100 μm cell strainers, followed by red blood cell lysis buffer (Roche) for 2-3 minutes in room temperature. Isolated epithelial cells were resuspended in growth factor-reduced Matrigel (Corning) and seeded in 24-well plates (20 μL/well). After polymerization at 37°C for 20 minutes, organoid culture medium was added, containing DMEM/F12 supplemented with FGF7, FGF10 and R-spondin-1 and with 10 μM DAPT (differentiation medium) for 14 days^37–39^. Cultures were maintained at 37°C in 5% CO₂ with medium changes every 3–4 days.

### Periodic Acid–Schiff (PAS) staining

To evaluate mucin secretion in airway organoids derived from COPD patients, PAS staining was performed. Airway organoids were fixed in 4% paraformaldehyde for 30 minutes at room temperature, followed by washing with phosphate-buffered saline (PBS). The samples were then incubated with periodic acid solution (1%, Sigma-Aldrich) for 10 minutes, rinsed with distilled water, and treated with Schiff’s reagent (Sigma-Aldrich) for 15 minutes at room temperature. After thorough washing with running tap water, the organoids were counterstained with hematoxylin for 1 minute to visualize nuclei. Stained organoids were mounted using an aqueous mounting medium and imaged under a bright-field microscope (EVIDENT VS 200). Quantification of mucin secretion was performed using ImageJ software (NIH). The PAS-positive area, representing mucin secretion, was measured and normalized to the total luminal area of the airway organoids. The ratio of PAS-positive area to luminal area was calculated for each organoid. At least 10 organoids per sample were analyzed, and the results were averaged for statistical comparison.

### Hematoxylin and Eosin (H&E) staining

The lung tissue was fixed in 4% paraformaldehyde solution for 24h and then dehydrated and embedded in paraffin. After removing the paraffin from the section, immerse the tissue in Harris’s Hematoxylin solution for a duration as required, typically 2–5 min. Rinse the tissue once again under running water to remove excess stain. Apply Eosin solution, usually for 1–2 min, to stain the cytoplasm. Rinse the tissue once more under running water and then dehydrate them in different concentrations of ethanol. Seal the tissue in a clearing and hydrophilic medium.

### Immunofluorescence staining for airway organoids

Airway organoids from COPD patients were fixed in 4% paraformaldehyde for 30 minutes at room temperature, permeabilized with 0.3% Triton X-100 in PBS for 15 minutes, and blocked with 5% bovine serum albumin (BSA, YEASEN) for 1 hour at room temperature. Primary antibodies targeting MUC5AC (anti-MUC5AC, 1:200 dilution, Abcam, cat#ab198294) and E-cadherin (anti-E-cadherin, 1:200 dilution, BD Transduction Laboratories, cat#610182) were applied overnight at 4°C. After washing with PBS containing 0.1% Tween-20 (PBST), samples were incubated with Goat anti-Rabbit Alexa FluorTM 555-conjugated secondary antibodies (1:1000 dilution, Invitrogen, cat#A32732) and Donkey anti-Mouse Alexa FluorTM 488-conjugated secondary antibodies (1:1000 dilution, Invitrogen, cat#A21202) for 2 hours at 37℃. Nuclei were counterstained with DAPI (1 μg/mL, Thermo Fisher Scientific) for 5 minutes.

### Immunofluorescence staining for lung tissues

Formalin-fixed, paraffin-embedded (FFPE) lung tissues from COPD patients and age-matched healthy controls were sectioned at 4 μm thickness, deparaffinized in xylene, and rehydrated through graded ethanol. Antigen retrieval was performed by boiling in 10 mM sodium citrate buffer (pH 6.0) for 20 minutes, followed by blocking with 5% normal goat serum (Vector Laboratories) in PBS containing 0.1% Triton X-100 for 10 min at room temperature. Sections were incubated overnight at 4°C with primary antibodies against CD169 (1:200, NOVUS Biologicals, cat#NB600-534), CD8a (anti-CD8a, 1:300, Cell Signaling, cat#85336S), MUC5AC (anti-MUC5AC, 1:200 dilution, Abcam, cat#ab198294), PDGFRα (1:200, Thermo Fisher, cat#MA5-38592), and alpha-smooth muscle actin (1:200, Servicebio, cat#GB111364-100), PROX1 (1:200, Proteintech, cat#11067-2-AP), and NFκB (anti-NFκB, 1:400, Thermofisher, cat#AB_2533906), then stained with Goat anti-Rabbit Alexa FluorTM 555-conjugated secondary antibodies (1:1000 dilution, Invitrogen, cat#A32732) and Donkey anti-Mouse Alexa FluorTM 488-conjugated secondary antibodies (1:1000 dilution, Invitrogen, cat#A21202) for 2 hours at 37°C. Nuclei were counterstained with DAPI (1 μg/mL, Sigma-Aldrich). Slides were mounted with ProLong™ Gold Antifade Mountant (Thermo Fisher). Imaging was performed on an EVIDENT VS 200 using 20×/40 objectives. Quantification included ≥5 random fields per section analyzed in ImageJ software (NIH).

### Statistical analysis

Statistical analyses were performed using GraphPad Prism (v.10.1.2) (for experimental data), and R (v.4.4.2), and Python (v.3.10.14) (for sequencing data and matched clinical variables). Comparisons between groups were conducted using χ2 tests or Fisher’s exact test for categorical variables. Student’s t-tests, Wilcoxon rank-sum tests and ANOVA were used for continuous variables. P values were showed as *p < 0.05, **p < 0.01, ***p < 0.001, ****p < 0.0001, n.s, not significant. Multiple-testing correction was performed using the Benjamini-Hochberg procedure to control the false discovery rate.

## Results

### A single-cell transcriptional atlas of COPD lung parenchyma

To build a single-cell transcriptional atlas of COPD, we collected human lung parenchyma samples from 101 individuals including healthy non-smoker controls (HC; N = 19), healthy smokers (HS; N = 22), mild COPD patients (GOLD stage I-II; N = 39) and severe COPD patients (GOLD stage III-IV; N = 21) (Figure 1A and Figure S1A-B). The individuals in our cohort are sex balanced, aged 29-84 years. We also obtained the relevant clinical information of the individuals at the time of sampling, and the number of AECOPD events within the following year (Figure 1B, S2 and Table S1). Finally, 748,085 high-quality cells were retained after the quality control procedures, with a median of 2,500 expressed genes per cell, which is higher than that reported in previous studies (Figure S3A-E)^14,18–20^.

**Figure 1.**
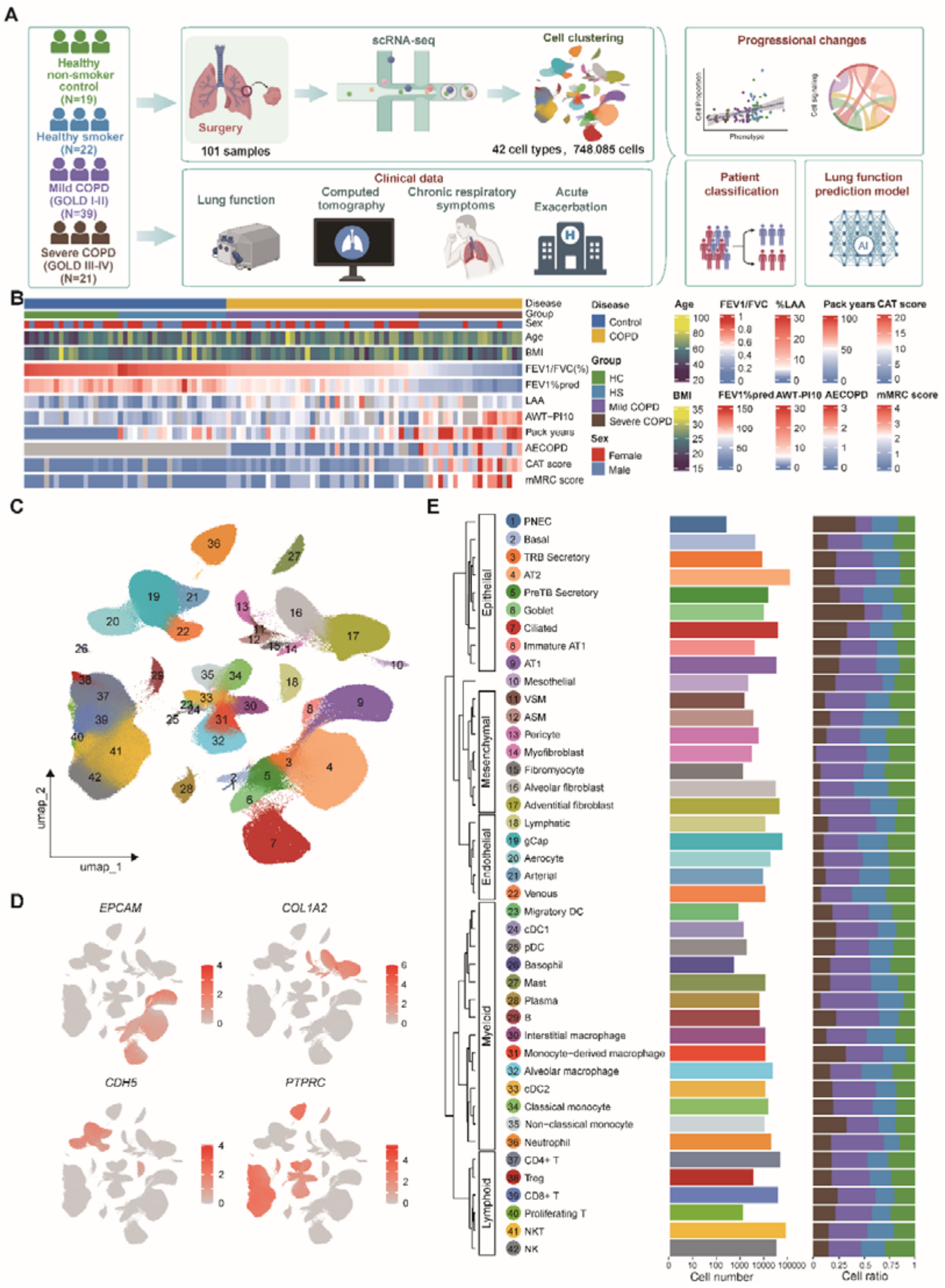
scRNA-seq identified cell types in lung parenchyma from healthy and COPD individuals. (A) The experimental workflow. The numbers of samples collected for each group are shown. (B) Cohort metadata overview. The heatmap shows measures of disease status, sample group, sex, age, BMI, pack-years, lung function, CT data, chronic respiratory symptom score and numbers of acute exacerbation in following one year for 101 samples. (C) UMAP plot shows embeddings of all cell types. Different color and numbers represent different cell types (E). (D) UMAP plots highlight expression of key marker genes in four major cell classes. (E) The cluster tree showing the similarity of expression profiles between different cell types. Bar plots show the number of cells (middle) and cell proportion in different groups (right) per cell type.

After clustering, a total of six major cell types were identified, including epithelial, mesenchymal, mesothelial, endothelial, myeloid and lymphoid cells (Figure S3F-H). Owing to pre-adjusting of cell populations, our data had a markedly higher proportion of non-immune cells than previous scRNA-seq studies (Figure S3I)^18,40^. We subsequently clustered the six major cell types into 42 high-resolution cell types and annotated all these cell types based on previously published markers^41–43^ (Figure 1C-D, S3J). Cell types within the same major cell classes showed higher similarity of the transcriptome and for almost every cell type (except PNEC and Basophil), there were over a thousand cells, comprising from all the four sample groups (Figure 1E).

### Airway epithelial cells exhibit profound alterations in COPD

We first classified the 230,323 epithelial cells into 9 cell types consistent with the previous datasets^40,41,43,44^. Meanwhile, a population of immature AT1 cells characterized by elevated energy metabolic activity were identified (Figure 2A and S4A-C). But the proportion of these cells among all AT1 cells did not change in COPD (Figure S4D).

**Figure 2.**
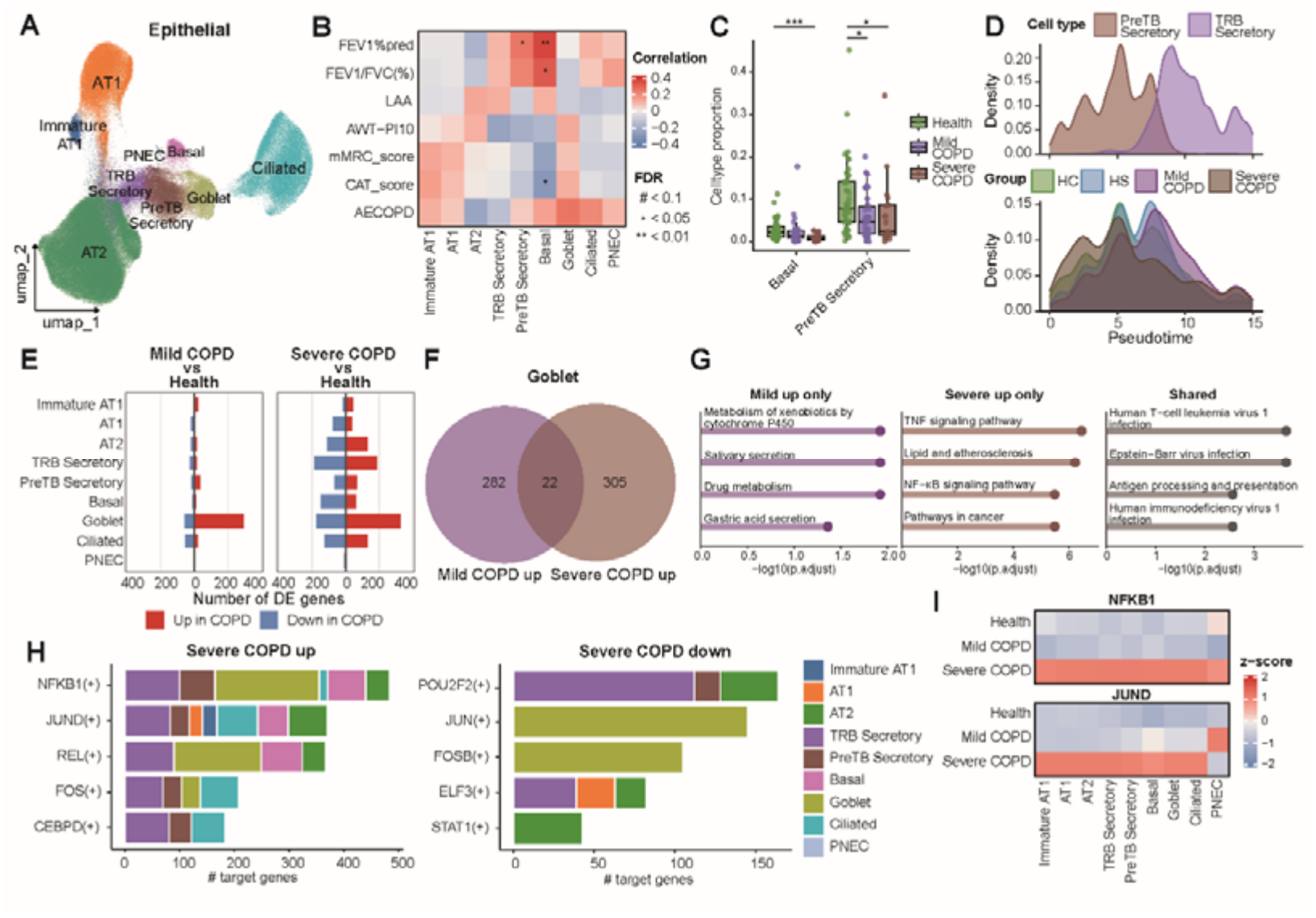
Epithelial cells exhibit profound alterations in COPD. (A) UMAP plot shows embeddings of epithelial cell types. Different colors represent different cell types. (B) Heatmap shows the correlation between different clinical traits and epithelial cell type proportion, adjusted by age and BMI. We report posterior discovery probabilities, FDR-adjusted (Benjamini–Hochberg). ^#^FDR < 0.10, *FDR < 0.05, **FDR < 0.01 (C) Box plot shows the proportion of basal and preTB secretory cells in epithelial cells between different patient groups. P value was calculated by a two-tailed Wilcoxon rank-sum test. (D) Curve charts show the cell distribution density colored by cell types (up) or groups (bottom) along pseudotime in PreTB secretory cell differentiation. (E) Bar plots show the number of upregulated (up) and downregulated (down) DEGs in different epithelial cell types. (F) Venn diagram shows the overlap between genes upregulated in goblet cells in mild and severe COPD. (G) Lollipop plots show KEGG pathway enrichment results for the gene sets defined in (F). (H) Bar plots show the sum of the number of target genes for each regulon across different epithelial cell types. Different colors represent different epithelial cell types. (I) Heatmap show the major transcription factor expression in different epithelial cell types across different groups.

Leveraging the cohort size and comprehensive clinical annotation of the atlas, we examined how lung tissue cell composition relates to heterogeneous COPD phenotypes, including lung function (including FEV1%pred and FEV1/FVC(%)), CT features (including LAA and AWT-PI10), symptom scores (including mMRC and CAT scores), and acute exacerbations in the following year (Figure 2B). Basal cells, which serve as stem cells in the airway epithelium, showed positive associations with both FEV1%pred and FEV1/FVC(%), consistent with previous studies^45,46^ (Figure 2B). Comparison of basal cell proportions between Healthy, Mild and Severe COPD groups also showed they were significantly reduced in the severe COPD patients (Figure 2C). PreTB secretory cells were similar to the Respiratory airway secretory (RAS) cells identified in the previous study^42^, which had been identified as progenitors for AT2 cells (Figure S4A). We showed that preTB secretory cells highly expressed genes related to cell-cell junction and positive regulation of development growth, and could also differentiate into AT2 cells by passing through TRB Secretory cell state (Figure S4E-F). These progenitor cells showed positive associations with FEV1%pred and reduced in COPD group (Figure 2B-C). In the meantime, the differentiation of preTB secretory cells was enhanced in mild COPD but decreased in severe COPD (Figure 2D and S4F), implying that the regenerative ability of preTB secretory cells becomes impaired in late COPD progression, potentially leading to defects in alveolar repair.

Next, we performed differential gene expression analysis within each epithelial cell type, comparing the mild COPD and severe COPD groups separately with healthy groups. We observed marked gene upregulation in goblet cells in mild COPD, with substantial differences in the sets of upregulated genes between mild and severe COPD (Figure 2E-F and Table S2). Functional enrichment analysis revealed that genes upregulated in goblet cells in mild COPD were associated with metabolic and secretory processes, whereas those upregulated in severe COPD were enriched in TNF and NF-κB signaling pathways (Figure 2G). Genes involved in antigen presentation were upregulated in both groups. These differences suggest that goblet cells may respond differently to stimulation. To functionally test this association, we established airway organoids from mild and severe COPD patients and challenged them with lipopolysaccharide (LPS) to mimic infection-induced exacerbations (Figure S4G). While the baseline goblet cell proportions were similar between groups, LPS stimulation induced a significantly greater increase in goblet cell differentiation and mucin production in organoids from severe COPD patients (Figure S4H-M). These results demonstrate heterogeneity of goblet cells between patients with mild and severe COPD.

To dissect the master transcriptional regulons in epithelial cells underlying COPD pathogenesis, we performed regulatory network inference analysis to identify candidate transcription factors (TFs) governing most differentially expressed genes (DEGs) across epithelial cells. As expected, NFKB1 and JUND were upregulated in most epithelial cell types in the severe COPD group (Figure 2H-I). Overall, our data demonstrated goblet cells exhibit profound gene expression alterations and NFKB1 plays as the master regulator in almost all epithelial cell types in severe COPD.

### Mesenchymal cells are broadly restructured in COPD

The 86,451 mesenchymal cells were further classified into 7 cell types (Figure 3A and S5A-B). In contrast to epithelial cells, the proportions of mesenchymal cell populations showed strong associations with both FEV1%pred and FEV1/FVC(%), suggesting more dramatic changes and extensive remodeling of mesenchymal cells in COPD (Figure 3B). The proportions of ASM cells increased as lung function deteriorated (Figure 3B). These cells are primarily located near airways, and their increase suggests ongoing thickening of the airway walls and narrowing of the airways. Alveolar fibroblasts and myofibroblasts, which are critical for alveolar formation and stabilization^41,47^, decreased as lung function deteriorated (Figure 3B-F). Cell-cell interaction analysis revealed that the WNT and BMP signaling between alveolar fibroblasts, myofibroblasts, and AT1/AT2 cells was downregulated in COPD (Figure 3G and S5C), suggesting reduced signals for alveolar regeneration. The adventitial fibroblasts, are predominantly located near the blood vessels, could be further divided into three subclusters. Advfibro_1 and Advfibro_3 cells are involved in physiological processes like axonogenesis, cell-substrate junction organization and adhesion, suggesting their roles in tissue structure and communication. While Advfibro_2 highly expressed pro-apoptotic and inflammatory genes, indicative of a disease-associated state (Figure 3H-I). Consistent with the assumption, the progression of COPD is marked by a significant shift in fibroblast populations: the beneficial Advfibro_1 subset decreases, while the pathological Advfibro_2 subset expands (Figure 3J). RNA velocity analysis indicated Advfibro_3 cells could transdifferentiate into the disease-associated Advfibro_2 cells (Figure 3K). Additionally, cell-cell interaction analysis also revealed that Advfibro_2 cells play a pro-inflammatory role by exhibiting stronger communication with immune cells like macrophages, potentially fueling chronic inflammation in COPD (Figure S5D).

**Figure 3.**
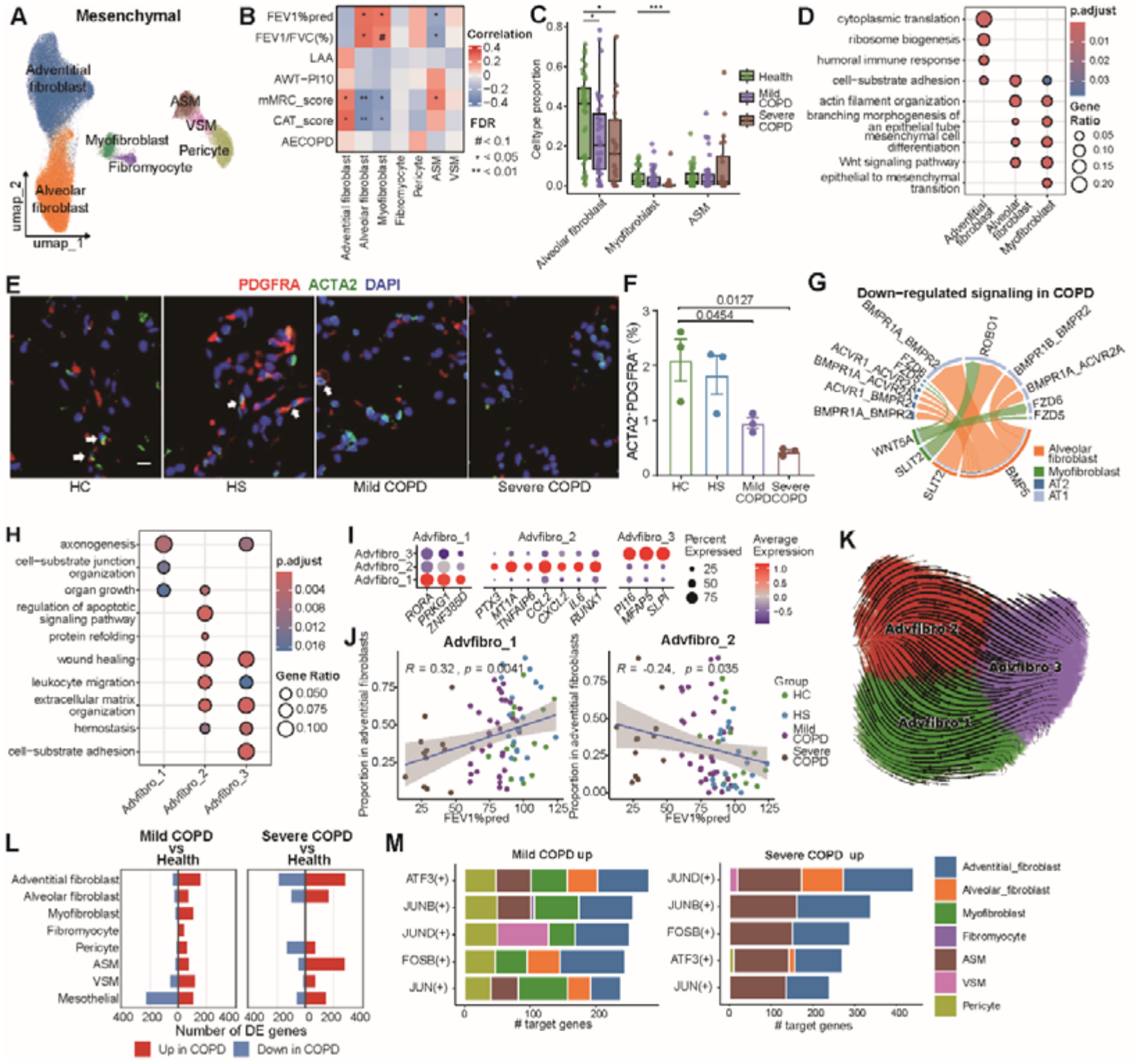
Mesenchymal cells are broadly restructured in COPD. (A) UMAP plot shows embeddings of mesenchymal cell types. Different colors represent different cell types. (B) Heatmap shows the correlation between different clinical traits and mesenchymal cell type proportion, adjusted by age and BMI. We report posterior discovery probabilities, FDR-adjusted (Benjamini–Hochberg). ^#^FDR < 0.10, *FDR < 0.05, **FDR < 0.01 (C) Box plot shows the proportion of alveolar fibroblast, myofibroblast and airway smooth muscle (ASM) cells in mesenchymal cells between different patient groups. P value was calculated by a two-tailed Wilcoxon rank-sum test. (D) Dot plot shows the enrichment of GO terms by marker genes of adventitial fibroblasts, alveolar fibroblasts and myofibroblasts. (E) Immunostaining of myofibroblasts in distal lung tissues from different patient groups. White arrows indicate myofibroblasts (PDGFRA+/ACTA2+). Scale bar, 10μm. (F) Bar plot shows the percentage of ACTA2^+^PDGFRA^+^ cells in distal lung tissues from different patient groups in Figure 3E (n = 3 per group). Data are presented as mean ± SEM. P values were calculated by unpaired two-tailed Student’s t-test. (G) Chord plot depicts the decreased interactions between AT1/AT2 cells and alveolar fibroblasts/myofibroblasts in COPD. (H) Dot plot shows the enrichment of GO terms by marker genes in three adventitial fibroblast subtypes. (I) Dot plot shows selected marker gene expression in three adventitial fibroblast subtypes. (J) Scatter plot shows the Pearson correlation between the proportion of Advfibro_1 (left) or Advfibro_2 (right) in adventitial fibroblasts and FEV1%pred, with 95% confidence interval shown. (K) RNA velocity analysis reveals Advfibro_3 cells are the origin in adventitial fibroblasts. Velocity fields were projected onto the UMAP plot. (L) Bar plots show the number of upregulated (up) and downregulated (down) DEGs in different mesenchymal cell types. (M) Bar plots show the sum of the number of target genes for each regulon across different mesenchymal cell types. Different colors represent different mesenchymal cell types.

Differential gene expression analysis revealed that numerous genes were already upregulated across multiple mesenchymal cell types in mild COPD (Figure 3L and Table S3). Subsequent transcriptional regulatory network inference suggested increased activity of ATF3 and AP-1 related transcription factors across these cell types (Figure 3M and S5F-G), indicating that injury and stress response programs may already be activated in mesenchymal cells in mild COPD.

### Significant changes of lymphatic and general capillary endothelial cells (ECs) in COPD

The 105,734 ECs were classified into 5 cell types (Figure 4A and S6A-B). We found the proportion of lymphatic ECs correlated negatively with lung function and positively with symptom scores, while that of general capillary EC (gCap) showed an opposite correlation with the corresponding phenotypes (Figure 4B). Consistent with this, we observed that the proportion of lymphatic EC significantly increased in COPD patients, while gCap significantly decreased in severe COPD patients (Figure 4C and 4E). Meanwhile, the proportion of lymphatic EC was also associated with the smoking status, elevated in both former and current smokers (Figure 4D). These findings suggest that lymphangiogenesis may be increased and the capillary network may be disrupted in patients with COPD. The lymphatic EC might play a role in recruiting cDC1 and migratory DC, as their abundance is significantly positively correlated with the abundance of these two types of DC cells (Figure S6C-D). These cells displayed enhanced interactions with dendritic cells through CCL21-CCR7 and MIF-CD74_CD44_CXCR4 signaling (Figure S6E). The proportion of Arterial EC is related to lung function and CAT score, but it did not show significant differences between the healthy and COPD patient groups (Figure 4B-C). Differential gene expression analysis and transcriptional regulatory network inference revealed that pronounced transcriptional changes in endothelial cells emerged only in severe COPD, accompanied by upregulation of NFKB1 and several AP-1 family transcription factors (Figure 4G, S6F and Table S4).

**Figure 4.**
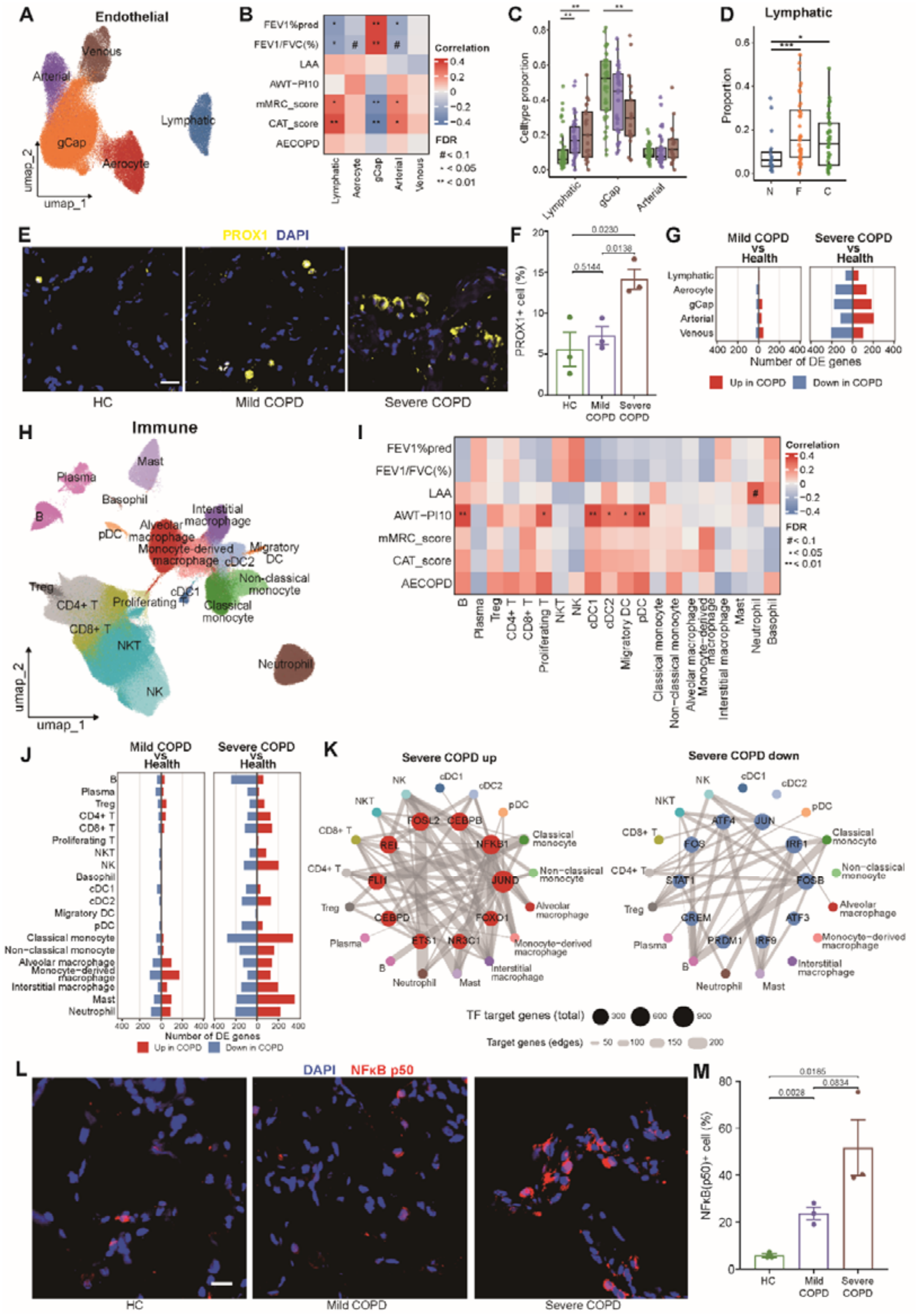
Various endothelial cell and immune cell types are altered in COPD. (A) UMAP plot shows embeddings of endothelial cell types. Different colors represent different cell types. (B) Heatmap shows the correlation between different clinical traits and endothelial cell type proportion, adjusted by age and BMI. We report posterior discovery probabilities, FDR-adjusted (Benjamini–Hochberg). ^#^FDR < 0.10, *FDR < 0.05, **FDR < 0.01 (C) Box plot shows the proportion of lymphatic, general capillary (gCap) and arterial endothelial cells (ECs) in endothelial cells between different patient groups. P value was calculated by a two-tailed Wilcoxon rank-sum test. (D) Box plot shows the proportion of lymphatic ECs in endothelial cells between patients with different smoking status. N, never smokers; F, former smokers; C, current smokers. P value was calculated by a two-tailed Wilcoxon rank-sum test. (E) Immunostaining of lymphatic ECs in distal lung tissues from different patient groups. Scale bar, 20μm. (F) Bar plot shows the percentage of PROX1+ cells in distal lung tissues from different patient groups in (E) (n = 3 per group). Data are presented as mean ± SEM. P values were calculated by unpaired two-tailed Student’s t-test. (G) Bar plots show the number of upregulated (up) and downregulated (down) DEGs in different endothelial cell types. (H) UMAP plot shows embeddings of immune cell types. Different colors represent different cell types. (I) Heatmap shows the correlation between different clinical traits and immune cell type proportion, adjusted by age and BMI. We report posterior discovery probabilities, FDR-adjusted (Benjamini–Hochberg). ^#^FDR < 0.10, *FDR < 0.05, **FDR < 0.01 (J) Bar plots show the number of upregulated (up) and downregulated (down) DEGs in different immune cell types. (K) Network plots show the number of target genes in TF regulons associated with different immune cell types. (L) Immunostaining of NFκB+ cells in distal lung tissues from different patient groups. Scale bar, 20μm. (M) Bar plot shows the percentage of NFκB+ cells in distal lung tissues from different patient groups (n = 3 each group). Data are presented as mean ± SEM. P value was calculated by unpaired two-tailed Student’s t-test.

### Various immune cell types are altered in COPD

Next, the 323,508 immune cells were classified into 20 cell types (Figure 4H and S7A-B). we identified more immune cell types (including B cell, Proliferating T cell, different DCs) were correlated with airway thickening (measured by AWT-PI10) (Figure 4I and S7D). And NK cells show significant decreased in proportion in the patient groups (Figure S7C). This pattern suggested that clinically relevant immune phenotypes cannot be determined by individual immune population alone. Differential gene expression analysis of immune cells revealed pronounced transcriptional changes in multiple myeloid populations, including several macrophage subsets, already in mild COPD (Table S5). In severe COPD, these changes were evident across most immune cell types (Figure 4J). Transcriptional regulatory network inference revealed marked upregulation of NFKB1 in severe COPD, consistent with the findings in epithelial, endothelial, and mesenchymal cells (Figure 4K and S7E). Subsequent immunofluorescence staining confirmed a significant increase in NFKB1 positive cells in the severe COPD group (Figure 4L-M). Interestingly, several stress-related transcription factors, including ATF3, ATF4, and FOS, were instead downregulated in immune cells in severe COPD (Figure 4K and S7F). These findings suggest that immune and structural cells respond differently to chronic inflammation in COPD.

### Classification of COPD patients demonstrates a lymphocyte-enriched endotype showing higher risk of AECOPD

Given that changes in individual immune-cell proportions were not prominent among COPD patients, we used NMF based on immune-cell proportions to reclassify patients into different endotypes. The NMF analysis revealed two stable factors: Factor 1 (F1) exhibiting significant enrichment of myeloid cells, and factor 2 (F2) demonstrating predominant lymphoid cell populations (Figure S8A-C). Based on factor loadings, the COPD patients were clustered into two groups by these modules: Lo-AE group characterized by higher proportions of myeloid cell types such as alveolar macrophage, neutrophil, monocyte-derived macrophage, etc., and Hi_AE group with higher proportions of lymphoid cell types such as CD4+ T, CD8+ T and NKT cell (Figure 5A). Frequent AECOPD (two or more moderate exacerbations or at least one severe exacerbation leading to hospitalization) was observed in 6 of 37 Hi_AE patients (16.2%) but none of the 20 Lo-AE patients (Figure 5B). Although this difference did not reach conventional statistical significance by Fisher’s exact test (p = 0.081), the direction of effect suggested a higher proportion of frequent exacerbators in Hi_AE group. The patients in the Hi-AE group experienced significantly more acute exacerbation events (p=0.048, Wilcoxon rank-sum test, Figure 5C). Furthermore, we calculated a study-defined AECOPD score by weighting exacerbation events according to clinical severity: mild events were assigned 1 point, moderate events 2 points, and severe events 3 points. We found that patients in the Hi_AE group had higher AECOPD scores (p = 0.033, Wilcoxon rank-sum test, Figure 5D). Demographics, smoking history, COPD severity, lung function, computed tomography features, peripheral blood leukocyte proportions, and symptom scores did not differ significantly between the two groups of patients (Table S6). After adjustment for age, sex, body mass index, and smoking pack-years, the Hi-AE endotype was still associated with higher, although not statistically significant, exacerbation-related outcomes, including any AECOPD (OR, 2.14; 95% CI, 0.55-8.27), frequent AECOPD (OR, 8.32; 95% CI, 0.54-129.14), AECOPD events (IRR, 1.67; 95% CI, 0.86-3.23), and study-defined AECOPD score (IRR, 2.09; 95% CI, 0.99-4.42) (Table S7). These results suggest that the lymphoid-enriched endotype is linked to a greater burden of exacerbations-related outcomes, although larger prospective cohorts are needed to confirm its independent association with exacerbations.

**Figure 5.**
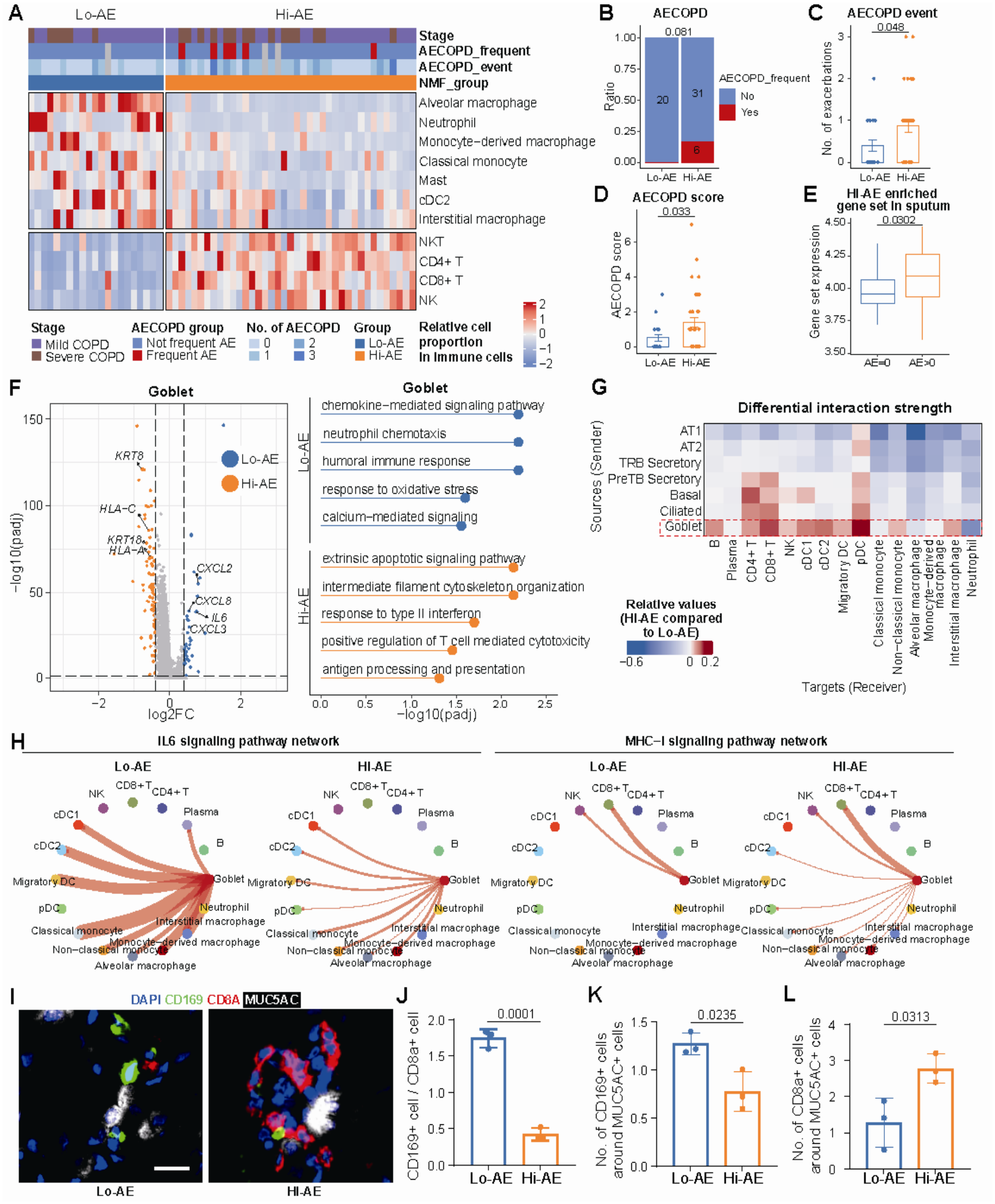
Classification of COPD patients on immune cells demonstrate lymphocytes associated with AECOPD. (A) Heatmap shows the classification of COPD patients on immune cells proportion based on NMF-based clustering. (B) Bar plot shows the proportion of patients with frequent acute exacerbation in following one year between NMF-based patient groups. P value was calculated by a two-tailed Fisher’s exact test. (C) Bar plot shows the average event number of acute exacerbations that occurred within following one year between NMF-based patient groups (Lo-AE group, n = 20; Hi-AE group, n = 37). Data are presented as mean ± SEM. P value was calculated by a two-tailed Wilcoxon rank-sum test. (D) Bar plot shows the average AECOPD score of acute exacerbations that occurred within following one year between NMF-based patient groups (Lo-AE group, n = 20; Hi-AE group, n = 37). Data are presented as mean ± SEM. P value was calculated by a two-tailed Wilcoxon rank-sum test. (E) Box plot shows the gene set scores of Hi-AE specific immune cell genes in public sputum RNA-seq datasets. P values were calculated by a two-tailed Wilcoxon rank-sum test. (F) Volcano plot shows the differential gene expression in goblet cells between different patient groups. Stick plots show the enrichment of GO terms by differential genes in goblet cells between different patient groups. (G) Heatmap shows differential interaction strength between Hi-AE and Lo-AE patient groups among different cell types. (H) Chord plots show IL6 and MHC-I signaling pathway network between different patient groups. (I) Immunostaining of goblet cell (MUC5AC+), alveolar macrophage (CD169+) and CD8+ T cell (CD8+) in distal lung tissues from different NMF-based patient groups. Scale bar, 20μm. (J) Bar plot shows the ratio of CD169+ cells to CD8a+ cells in distal lung tissues from different patient groups. (K) Bar plots show the number of CD169+ cells around MUC5AC+ cells in distal lung tissues from different NMF-based patient groups (n = 3 per group). (L) Bar plots show the number of CD8a+ cells around MUC5AC+ cells in distal lung tissues from different NMF-based patient groups (n = 3 per group). Data are presented as mean ± SEM. P values were calculated by unpaired two-tailed Student’s t-test.

### Independent validation of immune cell features in Hi-AE patients using sputum samples

Then we compared the molecular differences between the immune cells from the two groups of patients (Table S8). There were 85 genes higher expressed in the Hi-AE group, and they were enriched in biological processes including lymphocyte chemotaxis, regulation of lymphocyte migration, protein folding and positive regulation of kinase activity (Figure S9A-B). On the contrary, the 41 genes higher expressed in the Lo-AE group were related to neutrophil chemotaxis, myeloid leukocyte migration and response to tumor necrosis factor. As the immune features should be consistent between lung tissue and the lung microenvironment, we collected another COPD cohort containing RNA-seq data of the sputum which also contained AECOPD information^48^. We divided the patients into two groups according to whether they experienced AECOPD within one year after sampling. Using the Hi-AE group higher expressed genes as a signature (Table S9), we validated in the sputum data that it was significantly higher expressed in patients with AECOPD (AE > 0) (p=0.03, Figure 5E). Thus, we suspect that the signature could be a candidate prognostic maker for AECOPD which is applicable to various sample types.

### Goblet-immune cell crosstalk shapes the different endotypes

Clinical studies have shown that AECOPD is commonly accompanied by high mucus symptoms^12,49,50^.We then wondered whether goblet cells participated in recruiting different immune cell types in the two endotypes of patients. Excitingly, by comparing DEGs between goblet cells from the two groups (Table S10), we found that Hi-AE group expressed higher levels of MHC-associated genes that facilitated antigen presentation processes and subsequent T lymphocyte activation, while the Lo-AE group displayed higher expression levels of the chemokines *CXCL2*, *CXCL3* and *CXCL8*, which are known to mediate neutrophil chemotaxis and myeloid cell recruitment^51^ (Figure 5F). Further exploration of the interactions between goblet cells and immune cells revealed higher interaction strength between goblet cells and lymphocytes in the Hi-AE group (Figure 5G). Specifically, goblet cells in Hi-AE group engage CD8+ T cells via MHC-I pathway, whereas in Lo-AE group they preferentially communicate with myeloid cells via IL6 signaling (Figure 5H). Immunofluorescence confirmed spatial proximity of CD8+ T cells enriched near goblet cells in Hi-AE patients, while alveolar macrophages more abundant near goblet cells in Lo-AE patients (Figure 5I-L). These results suggest an important role of goblet cells in shaping the different endotypes by dynamic interactions with different immune cells.

### scPIT predicts lung function and identifies cell-type-specific contributions to predictions in COPD

To investigate transcriptional features associated with variation in lung function in COPD, we developed scPIT (single cell-based Phenotype Interpretation Transformer). This deep learning framework integrates single-cell gene expression and clinical features to jointly predict disease phenotypes and lung function (Figures 6A and S10A-D; Methods). In the validation cohort, predicted and measured lung function values were correlated (Pearson’s r = 0.86), and disease classification performance was evaluated separately (Figure 6B-C). We further assessed lung function prediction using a pooled external dataset comprising two published datasets^14,18^ with available lung function measurements (Figure S10E-G). The external evaluation provided additional evidence of predictive performance beyond the original cohort (Figure S10H-K).

**Figure 6.**
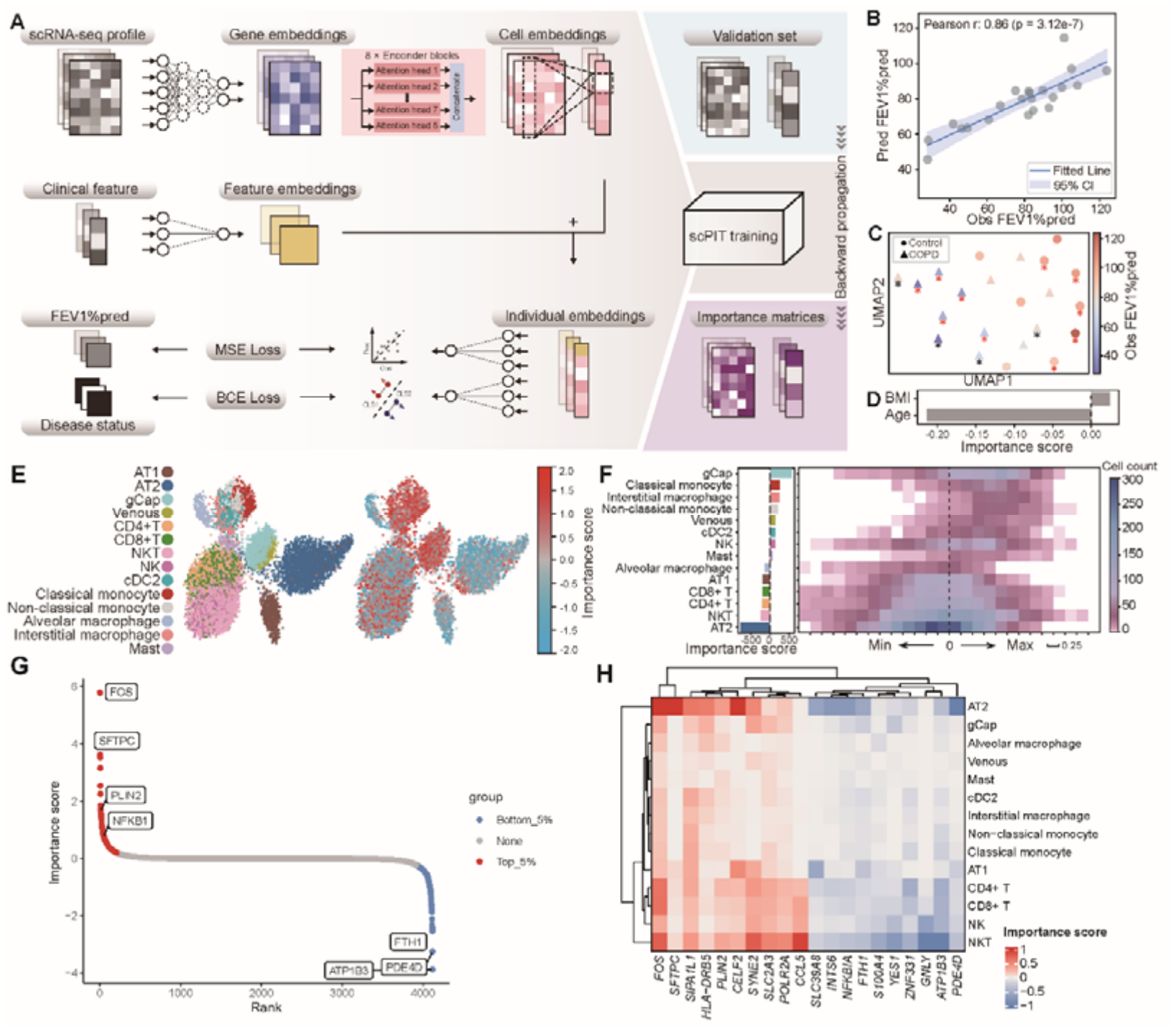
Pulmonary function prediction by scPIT model. (A) Overview of the scPIT model architecture. (B) Scatter plot shows the correlation between predicted FEV1%pred and observed FEV1%pred values in the validation set, with 95% confidence interval shown. (C) UMAP plot shows the individual embeddings (*: correctly predicted, red: used for DeepLIFT interpretability analysis). (D) Bar plot shows importance scores of clinical features computed by DeepLIFT. (E) UMAP plots show embeddings of cell types (left) and cell importance scores (right). (F) Bar plot shows the sum of importance scores per common cell type (left) and heatmap shows the number of cells in each binned importance score range (right). bin = 0.25. (G) Scatter plot shows the distribution of genes ranked by importance score. (H) Heatmap shows the top 10 and bottom 10 genes ranked by importance score in different cell types.

To explore the features contributing to model predictions, we performed an exploratory attribution analysis on 10 validation samples selected for accurate prediction (Figure 6C). We used DeepLIFT (Deep Learning Important FeaTures)^52^ to quantify feature contributions to predicted lung function relative to the reference input (Table S11). Positive and negative attribution scores indicate contributions toward higher and lower model outputs, respectively, relative to the reference prediction. Within this subset, age and BMI had negative and positive attribution scores, respectively (Figure 6D). Cell-type attribution scores were highest for gCap, classical monocytes, and interstitial macrophages, and lowest for AT2, NKT, and CD4⁺ T cells (Figure 6E-F). These differences describe how cell-type-associated expression features contributed to model predictions.

We next summed the signed attribution scores for each gene across all cells in the explanation subset and ranked genes by their aggregate scores. We visualized the cell-type-specific expression patterns of the 10 highest-ranked and 10 lowest-ranked genes (Figure 6G-H). *FOS* and *ATP1B3* had the highest and lowest attribution scores, respectively. These findings identify candidate transcriptional features contributing to lung function predictions in the selected samples and motivate further investigation of their biological relevance.

## Discussion

COPD involves cell-type-specific processes that disrupt airway and alveolar homeostasis and sustain chronic inflammation, yet their relationships to clinical heterogeneity remain incompletely characterized. This study provides a single-cell transcriptional atlas of human lung parenchyma across COPD severity stages, with smoking and nonsmoking controls, clinical phenotyping, and one-year AECOPD follow-up. Our analyses reveal remodeling across epithelial, mesenchymal, endothelial, and immune compartments, linking distinct cellular changes to heterogeneous clinical phenotypes (Figure 7).

**Figure 7.**
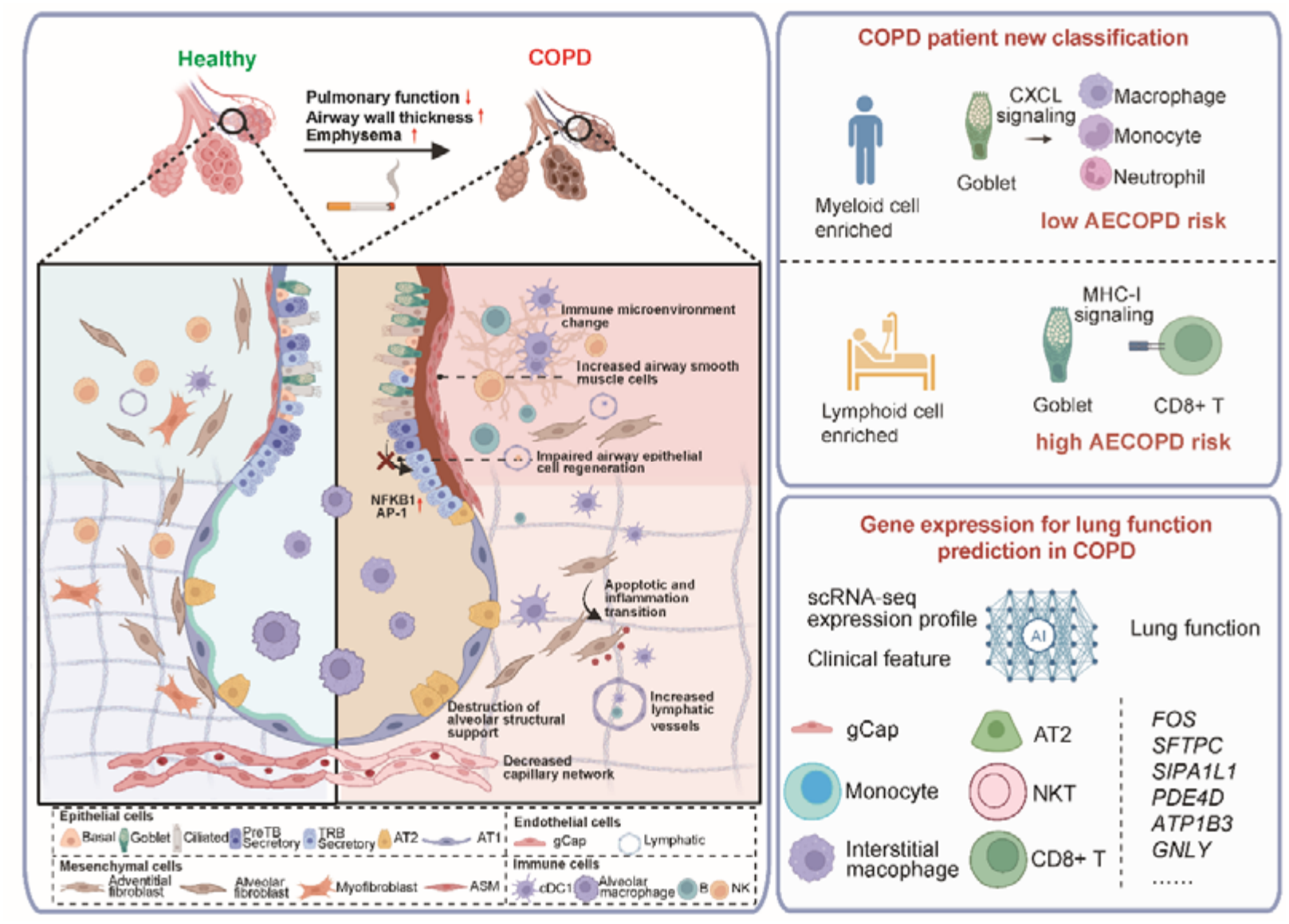
Summary of systemic changes in the lung tissues of COPD patients. The left panel depicts the cellular and molecular changes in COPD. The upper right panel demonstrates the novel COPD patient classification based on NMF method, accompanied by its distinct phenotypic characteristics and corresponding cellular and molecular characteristics. Right bottom panel demonstrates gene expression for lung function prediction in COPD.

Transcriptional alterations in goblet cells and multiple fibroblast and macrophage populations were evident even in mild COPD. Regulatory inference suggested increased *ATF3* and AP-1 activity in mesenchymal cells, consistent with injury and stress responses at this severity stage. In severe COPD, *NFKB1* was broadly upregulated across structural and immune compartments, whereas several stress-associated transcription factors, including *ATF3*, *ATF4*, and *FOS*, were downregulated in immune cells. These patterns suggest compartment-specific regulatory responses to chronic injury and inflammation. They identify pathways for mechanistic investigation but do not establish a temporal transition from stress responses to *NFKB1*-associated inflammation.

Clustering of immune cell composition identified myeloid-enriched and lymphoid-enriched candidate endotypes, with the latter showing a greater burden of subsequent AECOPD-related outcomes. Associations remained directionally consistent but did not reach conventional statistical significance after adjustment for age, sex, body mass index, and smoking pack-years. Lymphoid enrichment is consistent with previous reports of adaptive immune remodeling in COPD^53,54^. Peripheral blood leukocyte proportions did not differ significantly between the tissue-defined groups in this cohort. Their relationship to previously described type 2-high COPD remains to be determined. In an independent sputum cohort, the corresponding immune signature was elevated in patients with subsequent exacerbations, supporting its evaluation as a candidate biomarker. Specifically, the lymphoid-enriched endotype (Hi-AE) could inform development of a sputum-based PCR panel for prospective evaluation. Such a panel would require independent validation and assessment of its incremental value beyond established clinical predictors, particularly prior exacerbation history. Whether this immune profile predicts differential treatment benefit remains an open question for biomarker-stratified studies.

Goblet cell heterogeneity may provide an epithelial link to these immune differences. Organoids derived from severe COPD showed an exaggerated mucin response to LPS compared with those from mild COPD. These findings are consistent with the recognized contribution of mucus accumulation to COPD exacerbations^49,50^. However, the organoid experiments compared disease severity groups and did not directly test differences between the immune endotypes. Differences in inferred goblet cell–immune interactions, including MHC-I signaling, further suggest that epithelial states may be associated with distinct immune environments. The greater spatial proximity of goblet cells and CD8+ T cells in Hi-AE tissue support this association but does not establish functional antigen presentation. These observations motivate testing whether altered goblet cell states contribute to immune recruitment and exacerbation susceptibility. Trials of mucoregulatory agents, including N-acetylcysteine and carbocysteine, provide a clinical context for these findings^55,56^. Whether goblet cell signatures identify differential treatment benefit, or targeting goblet cell differentiation reduces exacerbation risk, remains to be tested.

scPIT integrated single-cell transcriptomes and clinical features to predict lung function, with performance evaluated in validation and pooled external datasets. Exploratory DeepLIFT analysis identified cell-type-specific and gene-level contributions to these predictions. The model also nominated *PDE4D*, a member of the PDE4 family targeted by roflumilast. Clinical studies of roflumilast have demonstrated improvements in lung function, reductions in exacerbations, and decreased sputum inflammatory cell counts in COPD^57,58^. Features such as *FOS* and *ATP1B3* represent candidates for functional investigation, rather than established intervention targets. Attribution scores describe contributions to model outputs relative to a reference input and do not establish causal effects on lung function. Their biological relevance requires perturbation studies, alongside evaluation of attribution stability across samples and cohorts. The requirement for tissue transcriptomes currently limits the use of scPIT as a routine clinical test.

Several limitations should be considered. The modest number of COPD participants and their restricted geographic and ethnic backgrounds limit statistical precision and generalizability. Larger cohorts are needed to establish whether the immune endotypes independently predict AECOPD risk. Pre-sampling exacerbation histories were unavailable, preventing distinction between pre-existing susceptibility and immune remodeling associated with previous events. Despite longitudinal exacerbation follow-up, lung tissue sampling was cross-sectional and cannot establish temporal sequences of cellular or transcriptional changes. Inferred regulatory networks and cell-cell communication require functional perturbation experiments to establish causal roles. Our analyses also focused on conventionally annotated cell types and may have overlooked disease-associated or transitional states^19^. Finally, model interpretation involved only 10 validation samples selected for accurate prediction; attribution stability requires assessment in unselected samples and independent cohorts.

In conclusion, this atlas links multicompartment tissue remodeling to clinical heterogeneity in COPD. The candidate immune endotypes, compartment-specific transcriptional programs, goblet cell findings, and scPIT-derived features provide a basis for mechanistic investigation and future patient stratification. Their clinical utility remains to be established. An interactive website supports further exploration of the atlas (http://www.copdatlas.com).

## Declarations

## Ethics approval and consent to participate

This study was approved by the Ethics Committee of The First Affiliated Hospital of Guangzhou Medical University (Approval No. 2018-92), and all procedures involving human tissues were conducted in accordance with the approved ethical guidelines.

## Clinical trial number

Not applicable.

## Consent for publication

Written informed consent for publication was obtained from the participant(s).

## Availability of data and materials

The raw sequence data of scRNA-seq have been deposited to Genome Sequence Archive (GSA) in the National Genomics Data Center, China National Center for Bioinformation/Beijing Institute of Genomics, Chinese Academy of Sciences under accession number HRA010782. The expression matrix files have been deposited in the Open Archive for Miscellaneous Data (OMIX) under accession number OMIX013344. The software and analysis code for reproducing the results are available on GitHub (https://github.com/fanxylab/COPDatlas or https://github.com/Yu-Lab-Genomics/scPIT). All other data are available in the article and its Supplementary files or from the corresponding author upon request.

## Authors’ contributions

X.F., Z.G., N.Z. and F.Y. conceived the project and designed the experiments. Q.Y., Z.M., J.L., X.X., W.X., J.J., Q.S. and Y.P. collected the samples. Z.M., Q.Y., X.X., J.Z. and W.X. performed tissue processing, single-cell RNA-seq experiments. Z.M. analyzed the scRNA-seq data. Q.Y. analyzed CT data. J.L. and S.Z. performed lung function prediction model construction. E.D. helped disease classification analysis. Q.Y. performed immunostaining, imaging, airway organoids culture and data analysis. Z.M., Q.Y., F.Y., Z.G. and X.F. wrote and revised the manuscript. All authors contributed to the discussion and interpretation of the results.

## Acknowledgments

We thank the Advanced Cell Technology Core Facility, Guangzhou National Laboratory for offering us the sequencing service in this study. Professor Pixin Ran from Guangzhou National Laboratory, and Professor Zhang Wang from South China Normal University gave guidance on the writing of this paper. Dr. Yuqiong Yang from Guangzhou Medical University provided information of the sputum bulk RNA-seq in the COPD cohort.

## References

1. Chen, S., Kuhn, M., Prettner, K., Yu, F., Yang, T., Barnighausen, T., Bloom, D.E., and Wang, C. (2023). The global economic burden of chronic obstructive pulmonary disease for 204 countries and territories in 2020-50: a health-augmented macroeconomic modelling study. Lancet Glob Health 11, e1183–e1193. 10.1016/S2214-109X(23)00217-6.

2. Barnes, P.J., Burney, P.G., Silverman, E.K., Celli, B.R., Vestbo, J., Wedzicha, J.A., and Wouters, E.F. (2015). Chronic obstructive pulmonary disease. Nat Rev Dis Primers 1, 15076. 10.1038/nrdp.2015.76.

3. Christenson, S.A., Smith, B.M., Bafadhel, M., and Putcha, N. (2022). Chronic obstructive pulmonary disease. Lancet 399, 2227–2242. 10.1016/S0140-6736(22)00470-6.

4. Agusti, A., Melen, E., DeMeo, D.L., Breyer-Kohansal, R., and Faner, R. (2022). Pathogenesis of chronic obstructive pulmonary disease: understanding the contributions of gene-environment interactions across the lifespan. Lancet Respir Med 10, 512–524. 10.1016/S2213-2600(21)00555-5.

5. Silverman, E.K. (2020). Genetics of COPD. Annu Rev Physiol 82, 413–431. 10.1146/annurev-physiol-021317-121224.

6. Martino, D.J., Bui, D.S., Li, S., Idrose, S., Perret, J., Lowe, A.J., Lodge, C.J., Bowatte, G., Moodley, Y., Thomas, P.S., et al. (2023). Genetic and Epigenetic Associations with Pre-Chronic Obstructive Pulmonary Disease Lung Function Trajectories. Am J Respir Crit Care Med 208, 1135–1137. 10.1164/rccm.202306-1025LE.

7. Cho, M.H., Hobbs, B.D., and Silverman, E.K. (2022). Genetics of chronic obstructive pulmonary disease: understanding the pathobiology and heterogeneity of a complex disorder. Lancet Respir Med 10, 485–496. 10.1016/S2213-2600(21)00510-5.

8. Fortis, S., Strand, M., Bhatt, S.P., Ten Eyck, P., Wendt, L., Parekh, T., Han, M.K., Hokanson, J.E., Kinney, G., Curtis, J.L., et al. (2025). Respiratory Exacerbations and Lung Function Decline in People with Smoking History and Normal Spirometry. Am J Respir Crit Care Med 211, 957–965. 10.1164/rccm.202401-0023OC.

9. Dransfield, M.T., Kunisaki, K.M., Strand, M.J., Anzueto, A., Bhatt, S.P., Bowler, R.P., Criner, G.J., Curtis, J.L., Hanania, N.A., Nath, H., et al. (2017). Acute Exacerbations and Lung Function Loss in Smokers with and without Chronic Obstructive Pulmonary Disease. Am J Respir Crit Care Med 195, 324–330. 10.1164/rccm.201605-1014OC.

10. Whittaker, H., Nordon, C., Rubino, A., Morris, T., Xu, Y., De Nigris, E., Mullerova, H., and Quint, J.K. (2023). Frequency and severity of respiratory infections prior to COPD diagnosis and risk of subsequent postdiagnosis COPD exacerbations and mortality: EXACOS-UK health care data study. Thorax 78, 760–766. 10.1136/thorax-2022-219039.

11. Bafadhel, M., McKenna, S., Terry, S., Mistry, V., Reid, C., Haldar, P., McCormick, M., Haldar, K., Kebadze, T., Duvoix, A., et al. (2011). Acute exacerbations of chronic obstructive pulmonary disease: identification of biologic clusters and their biomarkers. Am J Respir Crit Care Med 184, 662–671. 10.1164/rccm.201104-0597OC.

12. Hurst, J.R., Vestbo, J., Anzueto, A., Locantore, N., Mullerova, H., Tal-Singer, R., Miller, B., Lomas, D.A., Agusti, A., Macnee, W., et al. (2010). Susceptibility to exacerbation in chronic obstructive pulmonary disease. N Engl J Med 363, 1128–1138. 10.1056/NEJMoa0909883.

13. Chamaon, D., Lenferink, A., Bucsan, C., Van Dijk, S.H.B., Van Beurden, W.J.C., van der Valk, P., van der Palen, J., and Brusse-Keizer, M.G.J. (2026). Predictors of Acute Exacerbations in COPD: A Systematic Review. Int J Chron Obstruct Pulmon Dis 21, 540753. 10.2147/COPD.S540753.

14. Sauler, M., McDonough, J.E., Adams, T.S., Kothapalli, N., Barnthaler, T., Werder, R.B., Schupp, J.C., Nouws, J., Robertson, M.J., Coarfa, C., et al. (2022). Characterization of the COPD alveolar niche using single-cell RNA sequencing. Nat Commun 13, 494. 10.1038/s41467-022-28062-9.

15. Booth, S., Hsieh, A., Mostaco-Guidolin, L., Koo, H.K., Wu, K., Aminazadeh, F., Yang, C.X., Quail, D., Wei, Y., Cooper, J.D., et al. (2023). A Single-Cell Atlas of Small Airway Disease in Chronic Obstructive Pulmonary Disease: A Cross-Sectional Study. Am J Respir Crit Care Med 208, 472–486. 10.1164/rccm.202303-0534OC.

16. Rustam, S., Hu, Y., Mahjour, S.B., Rendeiro, A.F., Ravichandran, H., Urso, A., D’Ovidio, F., Martinez, F.J., Altorki, N.K., Richmond, B., et al. (2023). A Unique Cellular Organization of Human Distal Airways and Its Disarray in Chronic Obstructive Pulmonary Disease. Am J Respir Crit Care Med 207, 1171–1182. 10.1164/rccm.202207-1384OC.

17. Villasenor-Altamirano, A.B., Jain, D., Jeong, Y., Menon, J.A., Kamiya, M., Haider, H., Manandhar, R., Sheikh, M.D.A., Athar, H., Merriam, L.T., et al. (2023). Activation of CD8(+) T Cells in Chronic Obstructive Pulmonary Disease Lung. Am J Respir Crit Care Med 208, 1177–1195. 10.1164/rccm.202305-0924OC.

18. Watanabe, N., Fujita, Y., Nakayama, J., Mori, Y., Kadota, T., Hayashi, Y., Shimomura, I., Ohtsuka, T., Okamoto, K., Araya, J., et al. (2022). Anomalous Epithelial Variations and Ectopic Inflammatory Response in Chronic Obstructive Pulmonary Disease. Am J Respir Cell Mol Biol 67, 708–719. 10.1165/rcmb.2021-0555OC.

19. Zhang, Y., Wei, H., Nouws, J., Jiang, W., Brewster, R.M., Nguyen, J.P., Liang, S., Pass, S.M., Wang, W., Collin, F., et al. (2026). Aberrant cellular communities underlying disease heterogeneity in chronic obstructive pulmonary disease. Nat Genet. 10.1038/s41588-025-02480-z.

20. Huang, Q., Wang, Y., Zhang, L., Qian, W., Shen, S., Wang, J., Wu, S., Xu, W., Chen, B., Lin, M., and Wu, J. (2022). Single-cell transcriptomics highlights immunological dysregulations of monocytes in the pathobiology of COPD. Respir Res 23, 367. 10.1186/s12931-022-02293-2.

21. Liu, Z., Ren, X., Mu, M., Long, H., Lv, J., Feng, Z., Liu, J., Wang, J., Deng, H., Shi, F., et al. (2026). Single-Cell RNA Sequencing of Human Lung Tissues Reveals Metallothionein-Positive T Cells as a Novel Potential Marker of Susceptibility to Chronic Obstructive Pulmonary Disease. Adv Sci (Weinh) 13, e09332. 10.1002/advs.202509332.

22. Agusti, A., Celli, B.R., Criner, G.J., Halpin, D., Anzueto, A., Barnes, P., Bourbeau, J., Han, M.K., Martinez, F.J., Montes de Oca, M., et al. (2023). Global Initiative for Chronic Obstructive Lung Disease 2023 Report: GOLD Executive Summary. Eur Respir J 61. 10.1183/13993003.00239-2023.

23. Regan, E.A., Hokanson, J.E., Murphy, J.R., Make, B., Lynch, D.A., Beaty, T.H., Curran-Everett, D., Silverman, E.K., and Crapo, J.D. (2010). Genetic epidemiology of COPD (COPDGene) study design. COPD 7, 32–43. 10.3109/15412550903499522.

24. Wang, J.M., Ram, S., Labaki, W.W., Han, M.K., and Galban, C.J. (2022). CT-Based Commercial Software Applications: Improving Patient Care Through Accurate COPD Subtyping. Int J Chron Obstruct Pulmon Dis 17, 919–930. 10.2147/COPD.S334592.

25. Labaki, W.W., Agusti, A., Bhatt, S.P., Bodduluri, S., Criner, G.J., Fabbri, L.M., Halpin, D.M.G., Lynch, D.A., Mannino, D.M., Miravitlles, M., et al. (2024). Leveraging Computed Tomography Imaging to Detect Chronic Obstructive Pulmonary Disease and Concomitant Chronic Diseases. Am J Respir Crit Care Med 210, 281–287. 10.1164/rccm.202402-0407PP.

26. Estepar, R.S., Ross, J.C., Kindlmann, G.L., Diaz, A., Okajima, Y., Kikinis, R., Westin, C.F., Silverman, E.K., and Washko, G.G. (2012). Automatic Airway Analysis for Genome-Wide Association Studies in Copd. Proc IEEE Int Symp Biomed Imaging, 1467–1470. 10.1109/ISBI.2012.6235848.

27. Labaki, W.W., Martinez, C.H., Martinez, F.J., Galban, C.J., Ross, B.D., Washko, G.R., Barr, R.G., Regan, E.A., Coxson, H.O., Hoffman, E.A., et al. (2017). The Role of Chest Computed Tomography in the Evaluation and Management of the Patient with Chronic Obstructive Pulmonary Disease. Am J Respir Crit Care Med 196, 1372–1379. 10.1164/rccm.201703-0451PP.

28. Young, M.D., and Behjati, S. (2020). SoupX removes ambient RNA contamination from droplet-based single-cell RNA sequencing data. Gigascience 9. 10.1093/gigascience/giaa151.

29. Wolf, F.A., Angerer, P., and Theis, F.J. (2018). SCANPY: large-scale single-cell gene expression data analysis. Genome Biol 19, 15. 10.1186/s13059-017-1382-0.

30. Polanski, K., Young, M.D., Miao, Z., Meyer, K.B., Teichmann, S.A., and Park, J.E. (2020). BBKNN: fast batch alignment of single cell transcriptomes. Bioinformatics 36, 964–965. 10.1093/bioinformatics/btz625.

31. Xu, C., Prete, M., Webb, S., Jardine, L., Stewart, B.J., Hoo, R., He, P., Meyer, K.B., and Teichmann, S.A. (2023). Automatic cell-type harmonization and integration across Human Cell Atlas datasets. Cell 186, 5876–5891 e5820. 10.1016/j.cell.2023.11.026.

32. Cao, J., Spielmann, M., Qiu, X., Huang, X., Ibrahim, D.M., Hill, A.J., Zhang, F., Mundlos, S., Christiansen, L., Steemers, F.J., et al. (2019). The single-cell transcriptional landscape of mammalian organogenesis. Nature 566, 496–502. 10.1038/s41586-019-0969-x.

33. La Manno, G., Soldatov, R., Zeisel, A., Braun, E., Hochgerner, H., Petukhov, V., Lidschreiber, K., Kastriti, M.E., Lonnerberg, P., Furlan, A., et al. (2018). RNA velocity of single cells. Nature 560, 494–498. 10.1038/s41586-018-0414-6.

34. Bergen, V., Lange, M., Peidli, S., Wolf, F.A., and Theis, F.J. (2020). Generalizing RNA velocity to transient cell states through dynamical modeling. Nat Biotechnol 38, 1408–1414. 10.1038/s41587-020-0591-3.

35. Wu, T., Hu, E., Xu, S., Chen, M., Guo, P., Dai, Z., Feng, T., Zhou, L., Tang, W., Zhan, L., et al. (2021). clusterProfiler 4.0: A universal enrichment tool for interpreting omics data. Innovation (Camb) 2, 100141. 10.1016/j.xinn.2021.100141.

36. Jin, S., Guerrero-Juarez, C.F., Zhang, L., Chang, I., Ramos, R., Kuan, C.H., Myung, P., Plikus, M.V., and Nie, Q. (2021). Inference and analysis of cell-cell communication using CellChat. Nat Commun 12, 1088. 10.1038/s41467-021-21246-9.

37. Chan, L.L.Y., Anderson, D.E., Cheng, H.S., Ivan, F.X., Chen, S., Kang, A.E.Z., Foo, R., Gamage, A.M., Tiew, P.Y., Koh, M.S., et al. (2022). The establishment of COPD organoids to study host-pathogen interaction reveals enhanced viral fitness of SARS-CoV-2 in bronchi. Nat Commun 13, 7635. 10.1038/s41467-022-35253-x.

38. Konishi, S., Gotoh, S., Tateishi, K., Yamamoto, Y., Korogi, Y., Nagasaki, T., Matsumoto, H., Muro, S., Hirai, T., Ito, I., et al. (2016). Directed Induction of Functional Multi-ciliated Cells in Proximal Airway Epithelial Spheroids from Human Pluripotent Stem Cells. Stem Cell Reports 6, 18–25. 10.1016/j.stemcr.2015.11.010.

39. Zhou, J., Li, C., Sachs, N., Chiu, M.C., Wong, B.H., Chu, H., Poon, V.K., Wang, D., Zhao, X., Wen, L., et al. (2018). Differentiated human airway organoids to assess infectivity of emerging influenza virus. Proc Natl Acad Sci U S A 115, 6822–6827. 10.1073/pnas.1806308115.

40. Adams, T.S., Schupp, J.C., Poli, S., Ayaub, E.A., Neumark, N., Ahangari, F., Chu, S.G., Raby, B.A., DeIuliis, G., Januszyk, M., et al. (2020). Single-cell RNA-seq reveals ectopic and aberrant lung-resident cell populations in idiopathic pulmonary fibrosis. Sci Adv 6, eaba1983. 10.1126/sciadv.aba1983.

41. Travaglini, K.J., Nabhan, A.N., Penland, L., Sinha, R., Gillich, A., Sit, R.V., Chang, S., Conley, S.D., Mori, Y., Seita, J., et al. (2020). A molecular cell atlas of the human lung from single-cell RNA sequencing. Nature 587, 619–625. 10.1038/s41586-020-2922-4.

42. Basil, M.C., Cardenas-Diaz, F.L., Kathiriya, J.J., Morley, M.P., Carl, J., Brumwell, A.N., Katzen, J., Slovik, K.J., Babu, A., Zhou, S., et al. (2022). Human distal airways contain a multipotent secretory cell that can regenerate alveoli. Nature 604, 120–126. 10.1038/s41586-022-04552-0.

43. Kadur Lakshminarasimha Murthy, P., Sontake, V., Tata, A., Kobayashi, Y., Macadlo, L., Okuda, K., Conchola, A.S., Nakano, S., Gregory, S., Miller, L.A., et al. (2022). Human distal lung maps and lineage hierarchies reveal a bipotent progenitor. Nature 604, 111–119. 10.1038/s41586-022-04541-3.

44. Guo, M., Morley, M.P., Jiang, C., Wu, Y., Li, G., Du, Y., Zhao, S., Wagner, A., Cakar, A.C., Kouril, M., et al. (2023). Guided construction of single cell reference for human and mouse lung. Nat Commun 14, 4566. 10.1038/s41467-023-40173-5.

45. Ghosh, M., Miller, Y.E., Nakachi, I., Kwon, J.B., Baron, A.E., Brantley, A.E., Merrick, D.T., Franklin, W.A., Keith, R.L., and Vandivier, R.W. (2018). Exhaustion of Airway Basal Progenitor Cells in Early and Established Chronic Obstructive Pulmonary Disease. Am J Respir Crit Care Med 197, 885–896. 10.1164/rccm.201704-0667OC.

46. Rao, W., Wang, S., Duleba, M., Niroula, S., Goller, K., Xie, J., Mahalingam, R., Neupane, R., Liew, A.A., Vincent, M., et al. (2020). Regenerative Metaplastic Clones in COPD Lung Drive Inflammation and Fibrosis. Cell 181, 848–864 e818. 10.1016/j.cell.2020.03.047.

47. Basil, M.C., Alysandratos, K.D., Kotton, D.N., and Morrisey, E.E. (2024). Lung repair and regeneration: Advanced models and insights into human disease. Cell Stem Cell 31, 439–454. 10.1016/j.stem.2024.02.009.

48. Yan, Z., Chen, B., Yang, Y., Yi, X., Wei, M., Ecklu-Mensah, G., Buschmann, M.M., Liu, H., Gao, J., Liang, W., et al. (2022). Multi-omics analyses of airway host-microbe interactions in chronic obstructive pulmonary disease identify potential therapeutic interventions. Nat Microbiol 7, 1361–1375. 10.1038/s41564-022-01196-8.

49. Wan, E., Yen, A., Elalami, R., Grumley, S., Nath, H.P., Wang, W., Brouha, S., Manapragada, P.P., Abozeed, M., Aziz, M.U., et al. (2025). Airway Mucus Plugs on Chest Computed Tomography Are Associated with Exacerbations in Chronic Obstructive Pulmonary Disease. Am J Respir Crit Care Med 211, 814–822. 10.1164/rccm.202403-0632OC.

50. Kesimer, M., Ford, A.A., Ceppe, A., Radicioni, G., Cao, R., Davis, C.W., Doerschuk, C.M., Alexis, N.E., Anderson, W.H., Henderson, A.G., et al. (2017). Airway Mucin Concentration as a Marker of Chronic Bronchitis. N Engl J Med 377, 911–922. 10.1056/NEJMoa1701632.

51. Zhou, C., Gao, Y., Ding, P., Wu, T., and Ji, G. (2023). The role of CXCL family members in different diseases. Cell Death Discov 9, 212. 10.1038/s41420-023-01524-9.

52. Shrikumar, A., Greenside, P., and Kundaje, A. (2017). Learning important features through propagating activation differences. (PMlR), pp. 3145–3153.

53. Hogg, J.C., Chu, F., Utokaparch, S., Woods, R., Elliott, W.M., Buzatu, L., Cherniack, R.M., Rogers, R.M., Sciurba, F.C., Coxson, H.O., and Pare, P.D. (2004). The nature of small-airway obstruction in chronic obstructive pulmonary disease. N Engl J Med 350, 2645–2653. 10.1056/NEJMoa032158.

54. Kelsen, S.G., Aksoy, M.O., Georgy, M., Hershman, R., Ji, R., Li, X., Hurford, M., Solomides, C., Chatila, W., and Kim, V. (2009). Lymphoid follicle cells in chronic obstructive pulmonary disease overexpress the chemokine receptor CXCR3. Am J Respir Crit Care Med 179, 799–805. 10.1164/rccm.200807-1089OC.

55. Zheng, J.P., Kang, J., Huang, S.G., Chen, P., Yao, W.Z., Yang, L., Bai, C.X., Wang, C.Z., Wang, C., Chen, B.Y., et al. (2008). Effect of carbocisteine on acute exacerbation of chronic obstructive pulmonary disease (PEACE Study): a randomised placebo-controlled study. Lancet 371, 2013–2018. 10.1016/S0140-6736(08)60869-7.

56. Zheng, J.P., Wen, F.Q., Bai, C.X., Wan, H.Y., Kang, J., Chen, P., Yao, W.Z., Ma, L.J., Li, X., Raiteri, L., et al. (2014). Twice daily N-acetylcysteine 600 mg for exacerbations of chronic obstructive pulmonary disease (PANTHEON): a randomised, double-blind placebo-controlled trial. Lancet Respir Med 2, 187–194. 10.1016/S2213-2600(13)70286-8.

57. Calverley, P.M., Rabe, K.F., Goehring, U.M., Kristiansen, S., Fabbri, L.M., Martinez, F.J., M, and groups, M.s. (2009). Roflumilast in symptomatic chronic obstructive pulmonary disease: two randomised clinical trials. Lancet 374, 685–694. 10.1016/S0140-6736(09)61255-1.

58. Grootendorst, D.C., Gauw, S.A., Verhoosel, R.M., Sterk, P.J., Hospers, J.J., Bredenbroker, D., Bethke, T.D., Hiemstra, P.S., and Rabe, K.F. (2007). Reduction in sputum neutrophil and eosinophil numbers by the PDE4 inhibitor roflumilast in patients with COPD. Thorax 62, 1081–1087. 10.1136/thx.2006.075937.

